# A Reproducible Laser-Induced Burn Wound Model in *Galleria mellonella* for Burn Infection Research

**DOI:** 10.64898/2026.12.21.775871

**Authors:** Simon P. Booth, A. Toby A. Jenkins

**Affiliations:** Department of Chemistry, University of Bath, Claverton Down, Bath BA2 7AY, UK; Queen Victoria Hospital NHS foundation trust, East Grinstead, RH19 3DZ, UK

**Keywords:** *Galleria mellonella*, burn wound model, laser-induced thermal injury, *Pseudomonas aeruginosa*, polymyxin B, polyhexamethylene biguanide, antimicrobial treatment

## Abstract

**Background:** Experimental models are essential for investigating burn wound infection and evaluating novel antimicrobial treatments. However, existing models present limitations in cost, reproducibility, physiological relevance and ethical considerations. The *Galleria mellonella* larva offers a practical alternative to mammalian models, although existing methods of producing thermal injuries can result in substantial tissue damage and injury-related mortality. This study aimed to develop a reproducible, low-cost laser-mediated burn wound model and evaluate its suitability for investigating bacterial infection and topical antimicrobial treatment.

**Methods:** Sixth-instar *G. mellonella* larvae were subjected to thermal injury using either a heated nail or a commercially available diode laser. Wound morphology and depth were assessed histologically, and larval survival was monitored over 120 hours. The model was subsequently challenged with *Pseudomonas aeruginosa* PAO1, and the effects of topical hydrogel dressings containing polymyxin B or polyhexamethylene biguanide (PHMB) on larval survival were evaluated. Survival was analysed using Kaplan–Meier methods and log-rank testing, with additional comparisons of cumulative mortality at individual time points.

**Results:** Infection of laser-injured larvae with *P. aeruginosa* increased cumulative mortality to 80.0% at 72 hours, compared with 11.1% in uninfected burn controls. Topical treatment with PHMB- or polymyxin B-containing hydrogel dressings significantly reduced mortality at both 48 and 72 hours compared with untreated infected larvae. At 72 hours, cumulative mortality was 40.0% following PHMB treatment and 48.9% following polymyxin B treatment, compared with 80.0% in untreated infected controls (both p < 0.001). These findings demonstrate that the laser-mediated burn wound model can distinguish survival outcomes following bacterial infection and topical antimicrobial intervention. Laser-mediated injury resulted in approximately 17% mortality at 120 hours, compared with 100% mortality following hot-nail injury by 72 hours.

**Conclusions:** A commercially available, low-cost diode laser provides a practical method for producing controlled, survivable thermal injuries in *G. mellonella*. The resulting model supports experimental investigation of burn wound infection and demonstrates sensitivity to topical antimicrobial intervention. This approach offers an accessible *in vivo* platform for preliminary evaluation of antimicrobial compounds and wound dressings, providing a useful intermediate model between conventional *in vitro* systems and mammalian burn wound models.

## 1. Introduction

Serious burn injuries are estimated to affect over 8 million people per year across the globe with particularly high levels of morbidity and mortality in low and middle income countries (1). The primary cause of death worldwide in major burns is due to infection (2), with an estimated 12% of burn patients developing some form of infection during treatment (3). Many of these infections are obtained during hospital treatment: Oncul et al. found a nosocomial infection rate of 23.1 infections per thousand inpatient bed days (4) and Mcgill et al. found, in burned patients over 50 years old an overall infection rate of 31% (5). There is a clear need for innovation in burn care to reduce infection rates, including better treatment protocols, improved wound dressings and more accurate burn wound infection diagnosis.

Innovation in medicine generally requires the use of models, which allow for ethical study of new procedures, treatments and diagnostic methods, allowing for evidence of both safety and efficacy before first in human use. Such data is now a requirement for new medical devices in the European Union and United Kingdom, under the Medical Device Regulations (European Parliament and Council, 2017). In burns research, models allow standardisation of wounds and infection, with control of infection inoculum, species and strain type.

Current methods for modelling infection vary from simple *in vitro* models such as agar culture plates, microtiter plate biofilm models, flow biofilm (7), *ex vivo* models such as porcine skin, sophisticated tissue culture skin models such as LabSkin (8), to *in vivo* burn models using rodents or pigs. *In vitro* models are generally low-cost, provide a controlled environment for basic research but generally do not provide a realistic environment for understanding the complex interactions between organism and host. *Ex vivo* models are better, but it can be difficult to decontaminate endogenous microbes from the pig skin model, the cell culture skin models are generally higher cost, and neither model the host immune response. *In* models usually involving either punch biopsies or actual burns on live mammals including mice and pigs are used but are very high cost and in most countries are highly regulated, with concomitant ethical issues. *In vivo* models undoubtedly have some benefits, in that the immune response of the animal forms part of the measured response and potential toxicity of treatments can be observed as well as efficacy (survival) following infection and treatment.

In the United Kingdom the use of animals in research is highly restricted by legislation, Specifically, the Animals (Scientific Procedures) Act (9) which requires significant justification, as well as clear evidence of animal welfare and correct statistical powering before approval is given. The Act defines minimum standards for animal welfare and ethical justification of research. Staff working with mammals must complete approved training and hold a personal licence whilst the project and organisation must also have licences to conduct the research. The restrictions posed by the Act make *in vivo* research very expensive and many people have legitimate concerns about the ethics of animal use in scientific research.

Mice and rats are routinely used in some research laboratories. Anatomically the skin contains the same zones of epidermis, dermis and fat as humans and heals rapidly due to increased hair density and loose skin that contracts (7) due to thin muscle below the skin. They lack sweat glands and do not produce antimicrobial peptides such as defensins (8) in the skin or tissues. Animals must be anaesthetised, given analgesia and observed closely post injury for sign of pain or distress.

Porcine wound models are generally accepted as the preferred wound model for researching burn wound healing (10). Anatomically porcine skin has great similarities to human skin, in that the dermis has rete ridges, dermal papillae and a dense arrangement of collagen and elastic fibres (11), although tends to be somewhat stronger and have a thicker stratum corneum than human skin. Pigs generally have evolved a very active immune response and can fight bacterial infection better than many humans.

In the last 30 years, there has been a significant move by the scientific community to adopt the 3Rs, originally described by Russell and Burch (12) to reduce the numbers of animals used, replace with alternative methods such as *ex vivo* methods and refine by improving animal welfare. Through the past decade researchers have looked at alternative *in vivo* models, including invertebrates to examine host–pathogen interactions including *Caenorhabditis elegans*, a nematode (13), *Drosophila melanogaster*, the common fruit fly (14) and *Galleria mellonella* (15). Invertebrates potentially have significant benefits over mammals as they are generally low-cost, allowing for well powered studies. Invertebrates are specifically excluded from the Animals (Scientific Procedures) Act 1986 (16). The majority of research carried out in *G. mellonella* has involved the injection of microorganisms into the larvae (17) or administration of microorganisms and treatments through oral gavage (force-feeding)(18). Relatively few papers have been focused on the creation of wounds in the *G. mellonella* or treatment of wound infection. Rowley and Ratcliffe (19) reported on an incisional model in the late 1970s, whilst recently Maslova et al (20) reported the utility of using a red hot nail to create burn wounds on the dorsum of G. mellonella larvae.

### Galleria mellonella

The greater wax moth *G. mellonella* is found across the globe. Taxonomically *G. mellonella* belongs to the order *Lepidoptera* (21). It is a holometabolous insect, that is, it undergoes four developmental stages in its life cycle, namely, the egg, larva, pupa and adult (22, 23). *G. mellonella* are not thought to possess nociceptors thus, they are not believed to experience pain (24). They reproduce rapidly and do not have the husbandry and care costs associated with mammals (25) meaning high throughput and statistically relevant studies can be carried out at a much reduced cost. The larvae are between 10 and 30mm in size and therefore relatively easy to manipulate: to give injections, injuries or sample tissue and haemolymph (insect blood) for downstream analysis (26). *G. mellonella* share many genes for general function with larger mammals including Toll and Imd signalling pathways (27). *G. mellonella* also has a highly specialised humoral response to infection similar to mammals including circulating haemocytes (19), production of antimicrobial peptides, lysozyme (28) and melanisation (26). Rowley and Ratcliffe (19) investigated how *G. mellonella* was able to close wounds using histology and found processes analogous to mammals: initially, haemolymph clotted forming a scab, within hours haemocytes had aggregated around the wound further sealing it and melanisation began. Within 12 hours epidermal cells at edge of the wound start to migrate and wound closure begins.

### The Galleria mellonella burn wound model

A burn wound model using 6^th^ instar *G. mellonella* was proposed by Maslova et.al. as a method for assessing bacterial virulence in a live organism (20). The model utilised a red-hot nail to create an approximately 2mm^2^ burn when applied to the dorsum of the Galleria larvae. The larvae are then infected with the organism of choice and monitored at 37°C to assess mortality. Whilst the authors were able to demonstrate reproducibility in their laboratory, the burning required a high degree of operator skill. In our experience, many larvae injured with this technique received mortal injuries including massive haemolymph leak or fat body rupture in up to 50% of larvae injured this way (prior to infection).

Burn depth severity is a function of time duration, pressure of contact and temperature (energy) of the injury source. To create a reproducible model, these variables need to be controlled (29). To do this we investigated whether a low-cost, commercially available wood burning diode laser (Laserpecker LP1, 500mW 405nm blue-violet diode laser at 20cm distance), designed for hobbyists could produce reproducible injuries which the Galleria larvae could survive for up to 5 days. Using a laser as a thermal source meant no pressure was required, and energy delivery was constant. Previous experiments optimised laser duration on the larvae, such that a burn could be produced which was susceptible to bacterial infection (resulting in death in a significant number of cases) but did not in of itself have a significant mortality. In effect, this model could be compared of a human partial-thickness burn, whereas the previous approach by Maslova produced a more significant injury closer to a full-thickness burn with associated mortality (20).

## 2. Methods

### 2.1 Thermal injury of Galleria larvae: hot nail and laser methods

Galleria larvae with no sign of melanisation and good motility (actively moving) weighing at least 300 mg were selected from our in-house *G. mellonella* colony. Larvae were sedated by placing on a porous 3D printed plastic block connected to a stream of CO_2_. Larvae were injured using the Maslova technique or by two sequential 7.5 second (15 seconds total) passes of the laser to produce 2mm^2^ thermal injuries (figure 1). The laser lateral movement and time on larvae was controlled using the software supplied with the laser. The hot nail method involved heating a nail with a 2 mm^2^ head encased in cork (to prevent burning the operative) in a Bunsen burner flame until red hot and applying gently but firmly to the larvae for 4 seconds (figure 1).

**Figure 1.**
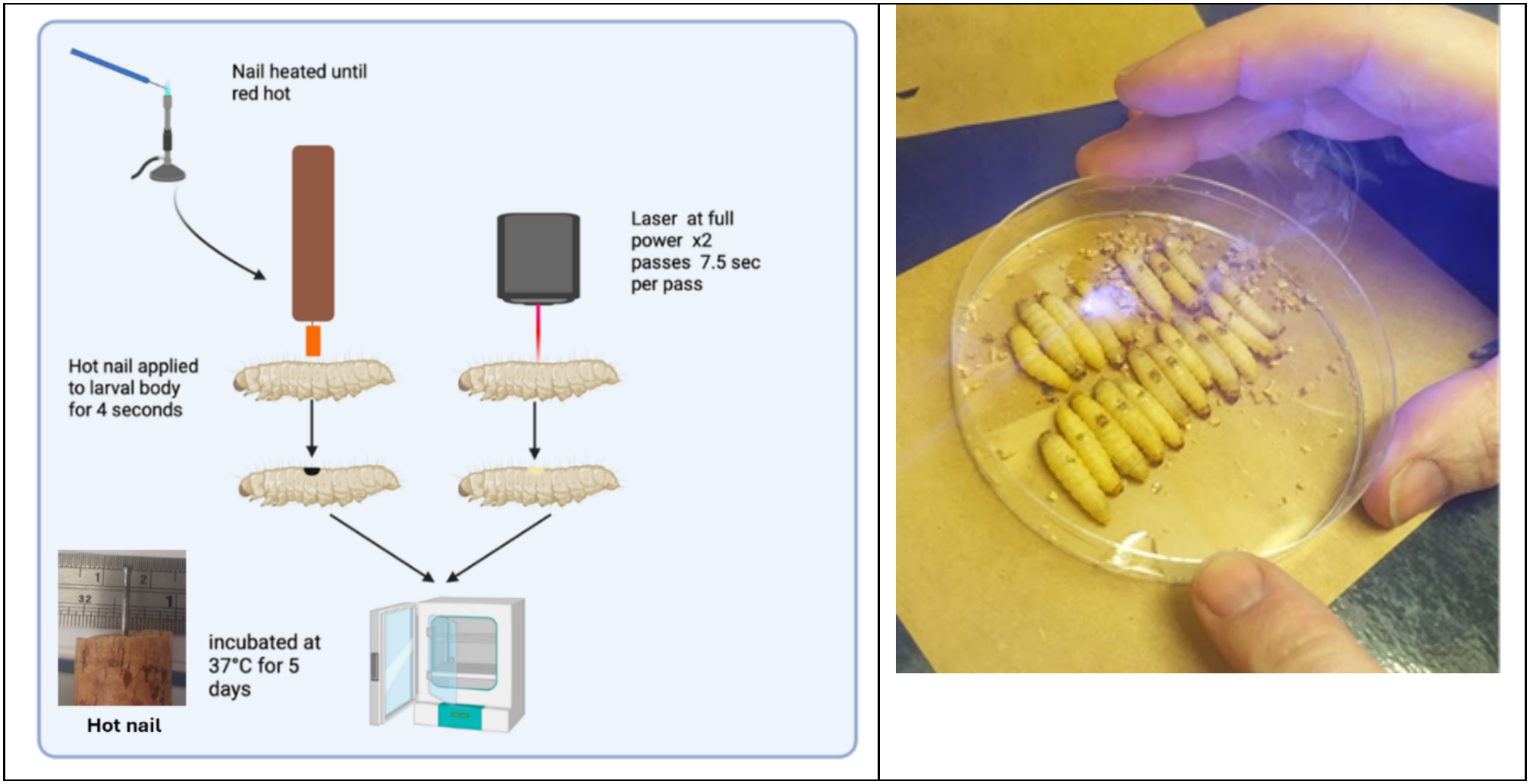
Galleria larvae burned either with hot nail or laser and incubated for 5 days with daily inspection to assess post-burn survival (left); photograph of laser burning larvae (right).

All experimental groups contained 30 larvae and were performed in triplicate (90 larvae per group). Post injury larvae were incubated at 37 °C and checked daily for signs of melanisation and reduced motility. Larval health was assessed using the health index scoring system described by Loh et al (30), with body melanisation and immobility taken as the primary indicators of death.

### 2.2 Burn infection and treatment with antimicrobial gel dressing

To further test the proposed model, we compared Galleria larvae survival following burning with / without *Pseudomonas aeruginosa* PAO1 infection. Overnight cultures of *P. aeruginosa* were prepared using a single colony of each organism placed into 5 ml of Luria-Bertani broth and grown overnight in a shaker incubator. Overnight cultures were serially diluted to 1x10^7^ CFU/ml. Within 10 minutes of burn injury, 10 μl of diluted bacterial broth was applied directly to the wound on the dorsal body.

To validate the model the efficacy of the wound disinfectant, Polyhexamethylene biguanide (PHMB), and the antimicrobial peptide, polymyxin B, in reducing burn wound infection mortality was assessed by incorporating into a hydrogel film designed to carry water-soluble cationic drugs (31). PHMB is extensively used for topical antisepsis in European hospitals, often sold under the name Prontosan label. Polymyxin B is a cationic peptide, with relatively high side-effects when used systemically and is often indicated for preferential topical administration.

The film is a composite hydrogel, containing two polymer components: a cryogenically cross-linked high molecular weight poly-vinyl alcohol (M_w_ > 128 kDa) (Sigma UK) and ground / sieved particles of partially cross-linked sodium polyacrylate, <100 µm diameter at 10:1 w/w ratio. The polymers were mixed in the dry state, then hydrated in deionized water and heated with stirring for 1 hour at 95 °C. PHMB or Polymyxin B, was added to the polymer mixture to a concentration of 2mg/ml. Gels were cooled and poured into plastic dishes to make a 2 mm thick film that could conform to the Galleria body before being frozen at -20 °C, and thawed to room temperature three times over 18 hours. This process cross-linked the PVA, creating a strong hydrogel, before finally the polymer was briefly rinsed in further deionized water to remove any non-bound antimicrobial. The drug loaded hydrogel was placed in conformal contact with the burned and infected Galleria larvae, who were confined such that they had limited movement to ensure continued hydrogel/antimicrobial contact on the wound and incubated at 37°C (Figure 2). Survival was assessed daily by observation and counting of melanised larvae.

**Figure 2.**
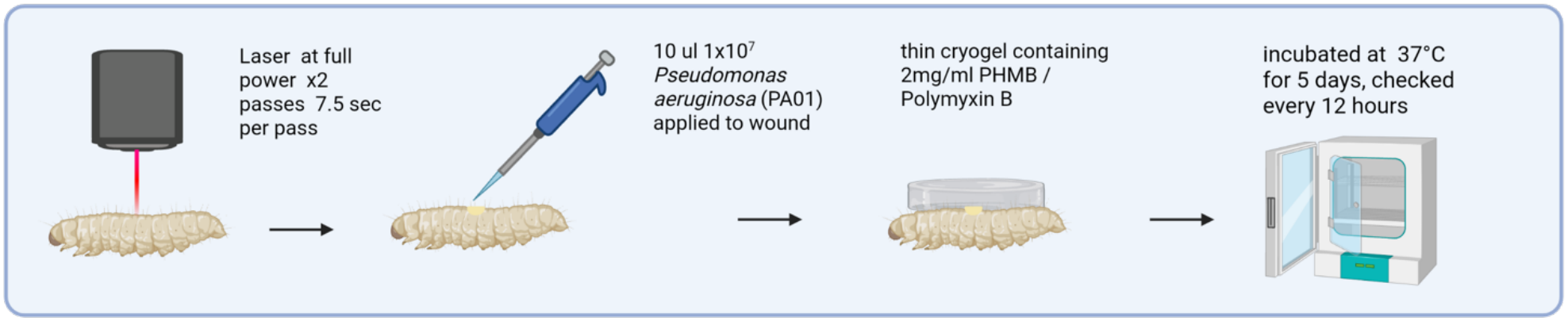
Larvae injured with laser pulse and infected with 10µl 1 x10^7^ CFU/ml Pseudomonas aeruginosa. A thin PAA/PVA cryogel containing 2mg/ml PHMB or 2mg/ml Polymyxin B is applied over the wound. The larvae are incubated at 37 °C and observed daily for survival using the Galleria health index score.

### 2.3 Histological assessment of burn wound depth

Injured larvae (n=30 per group) were sedated using CO_2_ and subsequently cooled in a −20 °C freezer for 10 minutes to induce euthanasia. As formalin does not readily penetrate the larvae’s chitinous exoskeleton, 100 μL of 10% neutral buffered formalin (NBF) was injected into the last left proleg to ensure fixation of internal organs and tissues and to prevent melanisation (32). The larvae were then placed in tubes containing NBF and maintained at 30 °C for 24 hours.

Prior to processing, each larva was transversely sectioned through the wound, and the resulting sections were placed together in embedding cassettes (Leica, 3802771). Samples were processed overnight using an 18-hour processing cycle. Following wax infiltration, each larva was further trimmed to include one body segment on either side of the wound to facilitate embedding. Sections were cut at 5 μm thickness and stained with haematoxylin and eosin (H&E) to evaluate tissue morphology. Slides were examined using a Zeiss Axioplan 2 microscope, with images captured using a 60 MP high-cloud microscope camera. Images were analysed using FIJI (33) with distances and areas calculated from images containing embedded scales .

### 2.4 Statistical methods

Survival data were analysed using Kaplan–Meier survival estimates, with individual larvae treated as separate observations and differences between treatment groups assessed using the log-rank test. For cumulative mortality analysis, three independent experimental replicates, each comprising 30 larvae per treatment, were analysed at 24, 48 and 72 hours. Cumulative mortality was expressed as mean percentage mortality ± standard deviation (SD) across the three replicates.

Differences between treatment groups at individual time points were assessed using bias-reduced binomial logistic regression, with experimental replicate included as a model factor to account for between-replicate variation. For each treatment and time point, the numbers of dead and surviving larvae within each replicate were used as the binomial response. Pairwise comparisons were adjusted for multiple testing using the Holm method. Statistical significance was defined as *p* < 0.05. Statistical analyses were performed using R (34), with the *survival (35)* package for Kaplan–Meier analysis and log-rank testing and the brglm2 package (36) for bias-reduced logistic regression.

For histological comparison and analysis images were assessed. The boundary between injured and non-injured tissue was identified and annotated. A smoothed curve was drawn to reconstruct the lost cuticle, and the depth of injury was measured. A minimum of four measurements were obtained from three histological sections per larva, with at least eight intervening sections between those selected for analysis. The mean value of these measurements was used to compare wound depth using Welch’s *t* test.

## 3. Results

### 3.1 Galleria mellonella survival as a function of burn method

Visual comparison (Figure 3) of the burns inflicted by the two methods (hot nail or laser) showed significant differences: hot nail burns appeared to have deep wounds which appeared charred. In contrast, laser burned larvae showed what appears to be a more superficial burn wound with no charring, in or around the wound edges.

**Figure 3.**
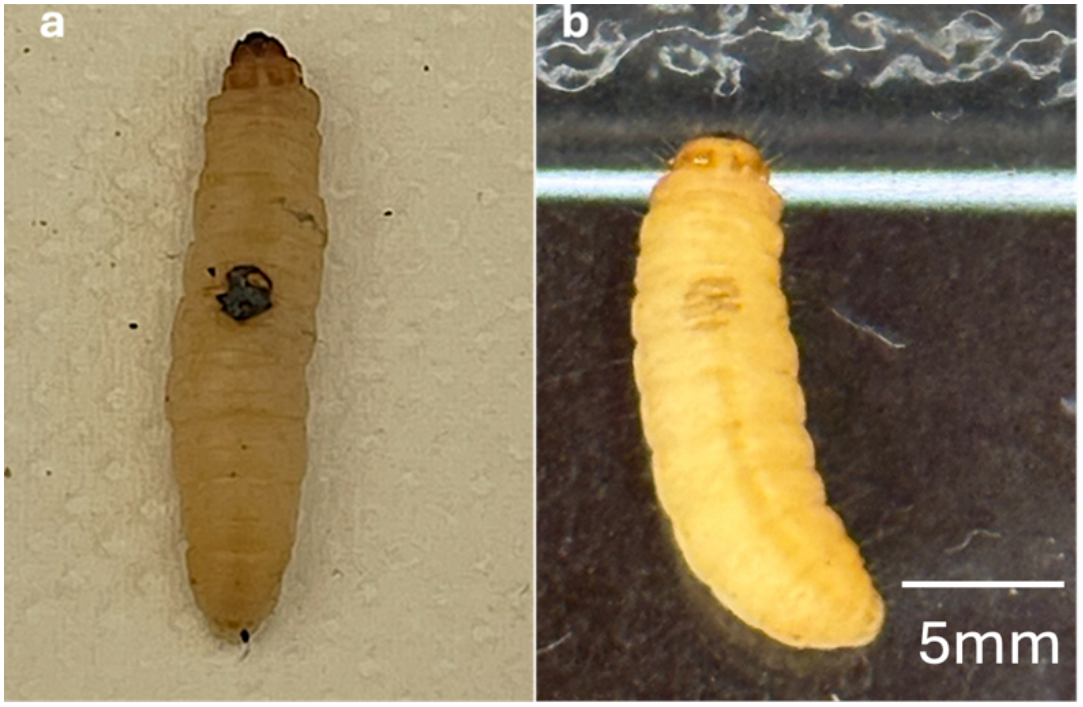
visual assessment of Galleria larvae immediately post-burn. Left (a) shows more severe injury from the hot nail method. Right (b) shows superficial injuries from the laser;

#### Histology

Histological analysis of hot-nail injuries (figure 4) compared with the laser injury demonstrated statistically significant differences. Laser injuries were superficial, with a mean depth of 19 μm (SD 2 μm). They remained localised within the perimeter of the 2 mm^2^ burn area. The injury penetrated the cuticle and epidermis, stopping in the upper circular muscles of the larvae. The hot-nail burns were fundamentally different, in that they penetrated beyond the intended target area and were deeper, 117 μm (SD 32 μm) penetrating through the longitudinal muscle into the haemocoel. Comparison of injury depth in histological sections from each group using Welch’s *t* test revealed a statistically significant difference (p <0.001) between the mean depth of the hot nail method and laser injury.

**Figure 4.**
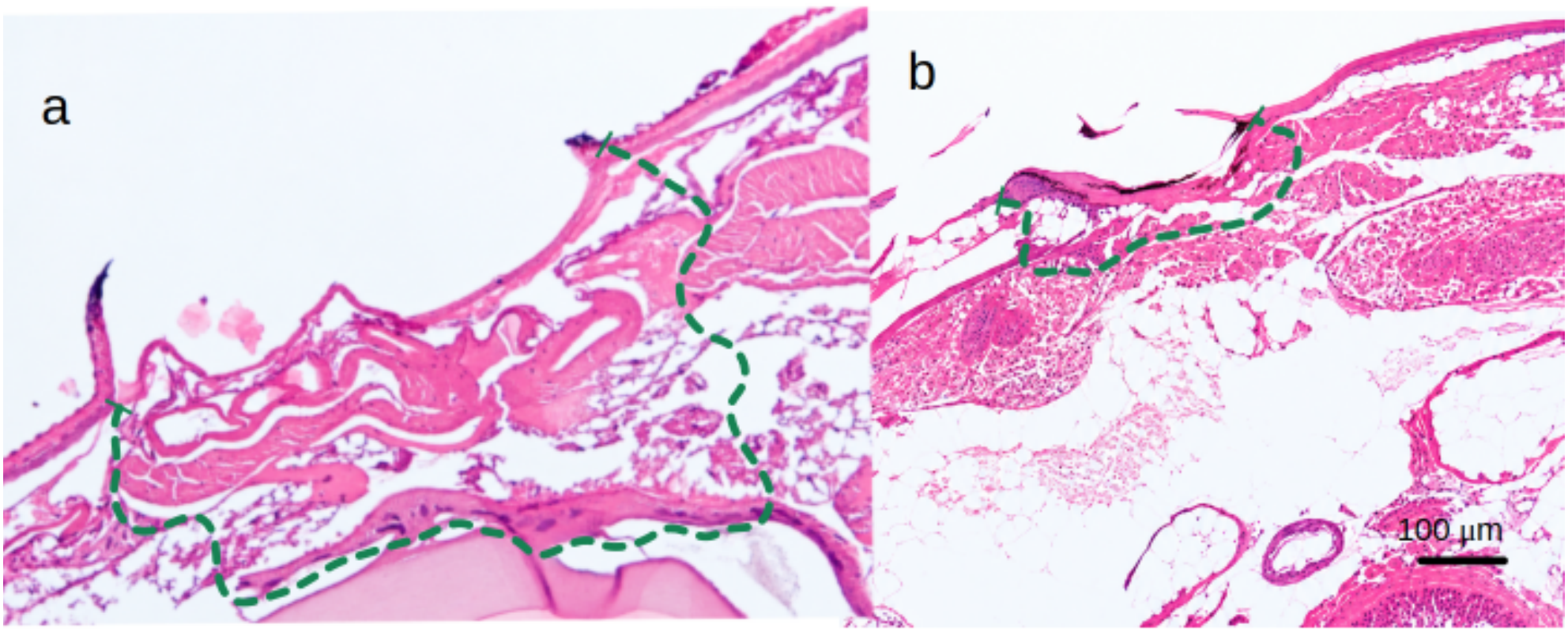
Histological comparison of hot-nail and laser burns with H&E staining at x40 magnification. a) Hot nail burn penetrates through the cuticle and through circular and longitudinal muscles with evidence of destroyed fat body tissue. b) laser mediated injury confined to target area, superficial injury through cuticle, epidermal layer with superficial penetration into circular muscle. arrows represent borders of tissue damage in horizontal plane.

Survival of *G. mellonella* larvae following hot-nail or laser-induced thermal injury was assessed over 120 hours and compared with uninjured controls (Figure 5). None of the laser-treated larvae required immediate euthanasia due to fat body rupture or excessive haemolymph loss. In contrast, 50 larvae subjected to hot-nail injury sustained severe tissue damage including fat body herniation requiring immediate euthanasia. These larvae were replaced and excluded from the subsequent survival analysis. Larvae surviving the initial injury were monitored for 120 hours.

**Figure 5:**
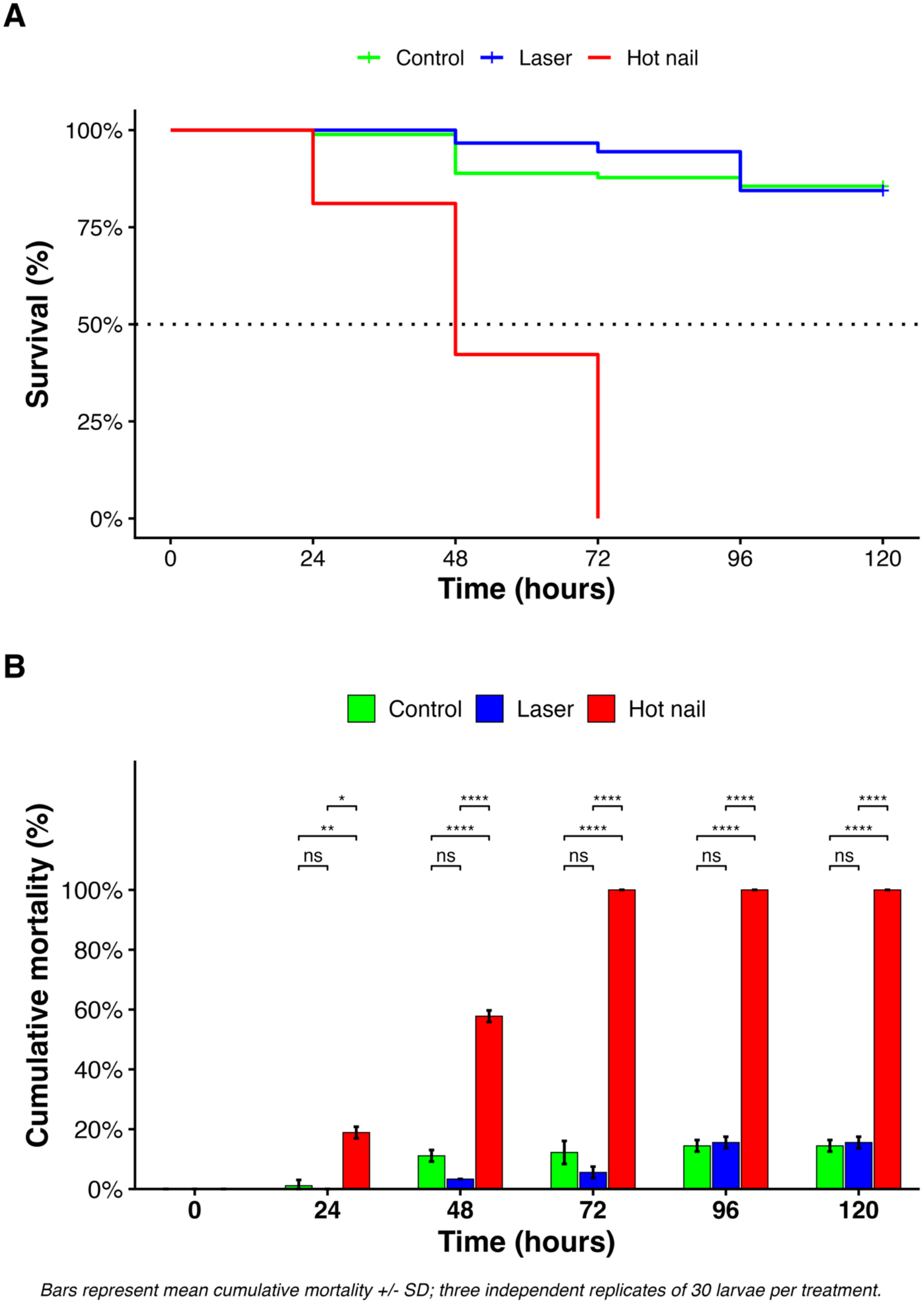
Survival of *Galleria mellonella* larvae following laser-induced or hot-nail thermal injury compared with uninjured controls over 120 hours. (A) Kaplan–Meier survival curves showing the proportion of surviving larvae in each treatment group. Survival distributions were compared using the log-rank test, which demonstrated a significant difference between laser- and hot-nail-injured larvae (*p* < 0.001). (B) Mean cumulative mortality (%) at each observation time point, with error bars representing standard deviation (SD) across three independent experimental replicates (n = 30 larvae per replicate; 90 larvae per treatment group).

At 24 hours, all laser-treated larvae remained alive, whereas the hot-nail group exhibited a mean mortality of 5 out of 30 larvae (SD = 0.58). Mortality in the hot-nail group increased to 17 out of 30 larvae at 48 hours, reaching 100% by 72 hours and remaining at 100% at the 120-hour endpoint. In contrast, mortality following laser injury remained low, with a mean of 1 death per 30 larvae at 48 hours and approximately 2 deaths per 30 larvae at 72 hours (mean = 1.6, SD = 0.56 across three experimental replicates). At 120 hours, cumulative mortality in the laser-treated group was approximately 17%, compared with 100% in the hot-nail group.

Interestingly, survival in the laser-treated group was numerically higher than in the uninjured control group during the first 72 hours, with comparable survival observed from 96 hours onwards. Kaplan–Meier survival analysis demonstrated a significant difference between the laser and hot-nail groups (log-rank test, *p* < 0.001). Results are presented as mean cumulative mortality across three independent experimental replicates of 30 larvae (Figure 5b), together with Kaplan–Meier survival curves (Figure 5a).

### 3.2 Post-burn survival following Pseudomonas aeruginosa infection and application of topical antimicrobials Polymyxin B and PHMB

The efficacy of topical antimicrobial treatment in reducing mortality following burn wound infection was investigated. Due to the high mortality associated with the hot-nail method (Figure 5), subsequent infection and treatment experiments were performed using laser-injured *G. mellonella* larvae.

Infection with *P. aeruginosa* PAO1 resulted in substantially increased mortality compared with uninfected burn controls. Mean cumulative mortality in infected, untreated larvae was 48.9% at 24 hours, increasing to 63.3% at 48 hours and 80.0% at 72 hours. In comparison, mortality in uninfected burn controls was 4.4%, 7.8% and 11.1% at the corresponding time points (Figure 6).

**Figure 6.**
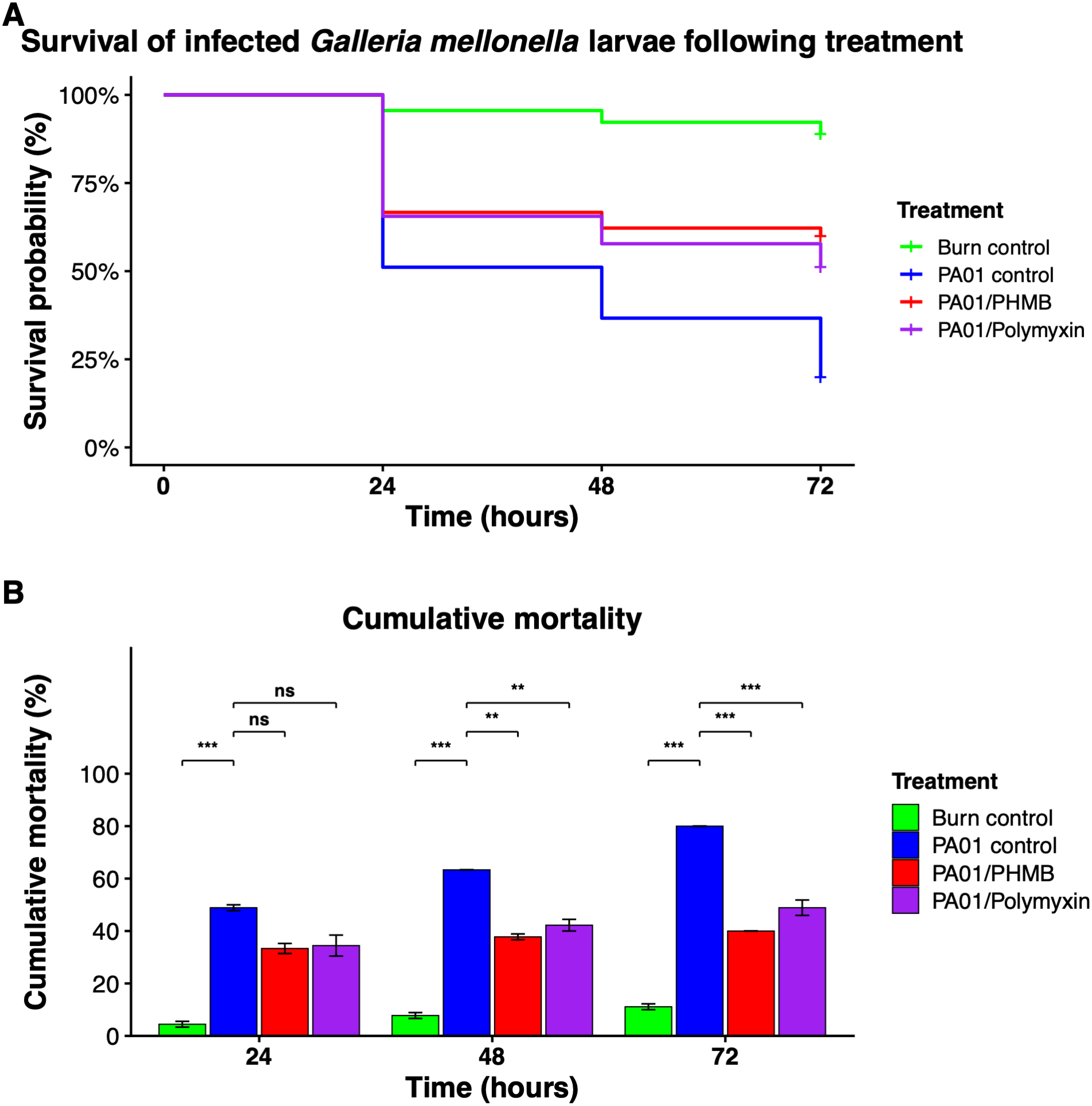
Survival of laser-injured *Galleria mellonella* larvae following *Pseudomonas aeruginosa* PAO1 infection and topical antimicrobial treatment over 72 hours. (A) Kaplan–Meier survival curves comparing uninfected burn controls, untreated *P. aeruginosa* -infected larvae, and infected larvae treated with polymyxin B- or polyhexamethylene biguanide (PHMB)-containing hydrogel dressings. (B) Mean cumulative mortality (%) at 24, 48 and 72 hours, with error bars representing standard deviation (SD) across three independent experimental replicates (n = 30 larvae per replicate; 90 larvae per treatment group). Differences in cumulative mortality between treatment groups at each time point were assessed using bias-reduced binomial logistic regression, with experimental replicate included as a model factor and pairwise comparisons adjusted using the Holm method. Both antimicrobial treatments significantly reduced cumulative mortality compared with untreated infected controls at 48 and 72 hours (*p* < 0.05). Significance: ns, not significant; *=**p** < 0.05; ** = **p** < 0.01;*** = **p** < 0.001.

Topical treatment with polymyxin B reduced cumulative mortality to 34.4% at 24 hours, 42.2% at 48 hours and 48.9% at 72 hours. Compared with untreated infected larvae, this reduction was not statistically significant at 24 hours (adjusted *p* = 0.076), but was significant at 48 hours (adjusted *p* <0.01) and 72 hours (adjusted *p* < 0.001).

Similarly, treatment with PHMB reduced cumulative mortality to 33.3% at 24 hours, 37.8% at 48 hours and 40.0% at 72 hours. Compared with untreated infected larvae, the reduction was not statistically significant at 24 hours (adjusted *p* = 0.0762),but was significant at 48 hours (adjusted *p* <0.01) and 72 hours (adjusted *p* < 0.001).

Although mortality was numerically lower following PHMB treatment than polymyxin B treatment at all three time points, the difference between the two treatments was relatively small compared with the reduction observed against untreated infected controls. Both antimicrobial treatments significantly improved survival outcomes at 48 and 72 hours following *P. aeruginosa* infection.

## 4. Discussion

The original *G. mellonella* burn wound model demonstrated that larvae approaching 6^th^ Instar could be injured with a hot nail reproducibly for burn infection studies (20). We struggled with the degree of dexterity and skill required to apply the hot nail with sufficient reproducible pressure, without killing / injuring a large proportion of the larvae. The hot nail was effective at creating an apparently full thickness burn in 50 cases a fatal injury, whereas the laser produced a far more superficial injury, similar to a partial thickness injury seen in humans which did not impact survival. In studies not presented here we have been able to see larvae burned using the laser and not infected survive up to 14 days, form cocoons and fully develop into adult moths.

Several reasons may exist for the discrepancy between our attempts to use the hot nail method as described by Maslova et al (20). Thermal injury severity is a function of temperature, time and pressure (37–39). Reproducibly controlling the heat of the hot nail from a Bunsen flame, applying consistent pressure for a precise time creates multiple potential areas of variation and as we observed during the initial experiment, minor variation could lead to devastating consequences.

From a clinical perspective, partial thickness burns are by far the most common type of burn, more painful than full-thickness and susceptible to infection. Hence a method for easily and reproducibly creating partial thickness burns in a low-cost model could have real utility in helping to accelerate the development of new compounds, dressings and methods for controlling burn wound infection.

Topical treatment with Polymyxin and PHMB hydrogels significantly improved survival following infection with *P. aeruginosa*. At 72 hours, mortality was reduced from 80% in untreated, infected larvae, to 48.9% with polymyxin and 40% with PHMB treatment, at 48 and 72 hours both agents significantly reduced mortality. These antimicrobials have a broad spectrum of Gram-positive and Gram-negative cover. Polymyxin is known to have establish activity is in gram-negative organisms by disrupting development in bacterial cell membrane integrity (40). In contrast, PHMB exhibits broad-spectrum activity against Gram-positive and Gram-negative bacteria through interactions with bacterial cell membranes and DNA, potentially disrupting membrane integrity and interfering with DNA replication (41). *G. mellonella* larvae tolerated the antimicrobial hydrogels with drug concentrations containing (2mg/ml), significantly above MIC levels.

Traditional testing of antimicrobial and chemo-therapeutic agents have a long history of animal research with hundreds of thousands of mice, rats, guinea pigs, rabbits and pigs used to test the efficacy of new compounds annually. Whilst the use of invertebrates, such as *G. mellonella* larvae is not currently accepted by regulators and competent authorities as a full replacement there is increasing data that *G. mellonella* can act as a partial replacement and, is able to give early evidence as to the viability of antimicrobial agents at a fraction of the cost of mammals in sample sizes which enable robust statistics.

## 5. Conclusions

This study demonstrates that a commercially available, low-cost diode laser can be used to produce controlled, reproducible and survivable thermal injuries in *G. mellonella* larvae. This method represents a significant improvement over the previously described hot nail burn model. Compared with the hot-nail method, laser-mediated injury produced more superficial and localised tissue damage, with significantly lower injury-related mortality. The ability to produce consistent injuries without excessive tissue destruction or immediate injury-related mortality provides an important advantage when investigating burn wound infection and antimicrobial treatment.

The utility of this non-mammalian invertebrate wound model was further demonstrated through infection with *P. aeruginosa*, which caused substantial mortality, and subsequent treatment with PHMB or polymyxin B containing hydrogel dressings, both of which significantly improved larval survival. These findings demonstrate that the model can detect increased mortality following bacterial infection and treatment-associated improvements in survival against a background of relatively low mortality from the initial thermal injury.

Although anatomical and immunological differences between insects and mammals limit direct extrapolation to human burn wounds, the model provides an accessible and economical platform for preliminary investigations of burn wound infection and antimicrobial efficacy. It offers a useful intermediate approach between conventional *in vitro* systems and more complex mammalian models, with potential applications in the evaluation of novel antimicrobial compounds, wound dressings and treatment-related toxicity.

### Limitations

We acknowledge some limitations in the development of this paper. As outlined, the cuticle and epidermis of *G. mellonella* do not closely resemble human skin in terms of their structural organisation, composition or barrier properties. Therefore, like any *in vitro, in vivo* or *ex vivo* model, findings obtained using this organism can only provide an indication of potential clinical relevance and cannot be directly extrapolated to human skin. The organism used to validate this model P. *aeruginosa PAO1* is a laboratory strain widely used in bacterial pathogenicity studies. Further studies, using clinical strains are ongoing and will be presented in due course.

## Acknowledgements

SPB would like to thank the Hospital Saturday Fund for financial support.

